# Binge alcohol-induced nitration causes blood-brain barrier and neuronal damage

**DOI:** 10.64898/2026.12.18.775235

**Authors:** Wiramon Rungratanawanich, Shoupeng Wei, Seong-Ho Yoo, Ying Chen, Vasilis Vasiliou, Julia Stevens, Greg T. Sutherland, Byoung-Joon Song

## Abstract

Alcohol-related brain damage (ARBD) involves hippocampal neurodegeneration, blood-brain barrier (BBB) disruption, and cognitive impairment, yet the molecular mechanisms remain poorly understood. Cytochrome P450-2E1 (CYP2E1), the principal alcohol-inducible metabolizing enzyme expressed in neurons and BBB endothelial cells, promotes oxidative post-translational modifications (PTMs), but its causal role in ARBD has not been established. Here, using post-mortem human hippocampal specimens from two independent alcohol use disorder cohorts, we demonstrate that CYP2E1 induction, protein nitration, and loss of BBB tight and adherens junction proteins (TJ/AJs) are consistent molecular hallmarks of human ARBD. Quantitative mass spectrometry-based proteomic analyses of human and mouse BBB endothelial proteins identified TJ/AJs as the most prominently nitrated targets, with enrichment of ubiquitin-proteasomal degradation pathways, establishing nitration-induced TJ/AJ degradation as a key mechanism of BBB disruption. Global and brain-specific *Cyp2e1*-knockout mice were fully protected from alcohol-induced neurodegeneration, BBB disruption, and cognitive impairment, whereas *Nox2*-knockout mice were not (despite NOX2 being another oxidative stress source), establishing CYP2E1 as the primary driver of oxidative PTMs in ARBD. CYP2E1 inhibition recapitulated these protective effects in neuronal and BBB endothelial cells. These findings establish CYP2E1-mediated nitration of BBB TJ/AJs as a crucial mechanism of BBB disruption and identify CYP2E1 as a therapeutic target in ARBD.

## Introduction

Excessive alcohol (ethanol) consumption contributes to more than 200 diseases worldwide, frequently resulting in alcohol-related brain damage (ARBD) for people with alcohol use disorder (AUD)^1^. In the United States, binge drinking remains the most prevalent pattern of misuse, accounting for more than 77% of alcohol-associated economic loss, totaling $249 billion^2^. Many people with ARBD exhibit abnormal behaviors, poor decision-making, disrupted motor function, and neurodegeneration-related cognitive impairment, particularly within the vulnerable hippocampal and prefrontal cortex regions. These pathological hallmarks caused by various diverse mechanisms, including oxidative stress and inflammation, are also observed in binge alcohol-exposed rodent models, confirming a conserved mechanism of ARBD across species^3^.

The blood-brain barrier (BBB) maintains critical cerebral homeostasis by tightly regulating the exchange of a variety of molecules between the systemic circulation and brain. A healthy BBB prevents neuronal damage from potentially toxic molecules produced and accumulated in the peripheral tissues. The main components of BBB are microvascular endothelial cells containing various tight and adherens junctional complex proteins (TJ/AJs), such as claudin-5, occludin, ZO-1, and E-cadherin. The structural and functional integrity of TJ/AJs is critical for maintaining high endothelial electrical resistance and low paracellular permeability in normal conditions^4^. In many neurodegenerative disorders, including ARBD, Alzheimer’s disease, Parkinson’s disease, stroke, and HIV-associated dementia, the BBB structure and function are suppressed and/or damaged. In clinical findings, post-mortem brain analysis from AUD people revealed significant BBB disruption and neurodegeneration^5–7^. Consistently, both *in vivo* and *in vitro* preclinical models demonstrate that excessive alcohol exposure promotes oxidative stress and loss of TJ/AJs, resulting in BBB disruption and subsequent neurodegeneration^8,9^.

Cytochrome P450-2E1 (CYP2E1) is the major ethanol-inducible enzyme involved in oxidative alcohol metabolism and plays a crucial role in generating oxidative stress, leading to multiple post-translational protein modifications (PTMs) and tissue injury^10^. CYP2E1 is ubiquitously expressed across tissues and organs. In the brain, CYP2E1 is present in all regions, including the hippocampus and prefrontal cortex. Notably, it is also located on brain microvascular endothelial cells of the BBB, where it can oxidatively metabolize alcohol locally^11,12^. Compared to other major alcohol-metabolizing enzymes—such as alcohol dehydrogenase, which rarely functions in brain alcohol metabolism, or peroxisomal catalase, which is not inducible by alcohol—CYP2E1 stands out as the primary inducible enzyme in the brain. This positions CYP2E1 as a key promoter of alcohol-induced oxidative stress, ultimately contributing to ARBD, neurodegeneration, and cognitive impairment^13^.

PTMs are functional regulators of protein activity. They represent various chemical modifications of proteins that influence cellular functions. Aberrant PTMs can mediate pathological processes, such as abnormal proteolysis, mitochondrial dysfunction, impaired autophagy, and systemic inflammation, ultimately leading to cell and organ damage. While CYP2E1 is known to promote oxidative PTMs, particularly nitration followed by ubiquitin-dependent proteolysis, in multiple organs^14^, its specific role in the brain and at the BBB under normal and alcohol-exposed conditions remains elusive. Critically, whether CYP2E1 causally promotes alcohol-induced BBB disruption, neurodegeneration, and cognitive impairment remains largely unknown.

In this study, we investigated the causal role of CYP2E1 in ARBD and BBB disruption by analyzing human post-mortem brain specimens from apparently normal control and AUD individuals. To identify BBB modifications, we isolated BBB endothelial cells and affinity-purified nitrated proteins, which were subsequently characterized by mass spectrometry (MS)-based proteomic analysis. To further support these findings, we employed a comparative approach between wild-type (WT) and global *Cyp2e1*-knockout (KO) mice subjected to binge alcohol (ethanol) exposure. We established a critical role of CYP2E1 in alcohol-mediated BBB disruption and neurodegeneration by conducting neurochemical, proteomic, and confocal analyses. This critical role of CYP2E1 in ARBD was further elucidated through comparative analyses with NOX2/gp91^phox^-deficient mice, as NOX2 is another well-recognized source of alcohol-induced oxidative stress implicated in alcohol-related tissue injury^15,16^. Notably, we also isolated BBB endothelial cells for MS-based proteomic profiling, followed by immunoblot confirmation. Besides, we generated brain-specific *Cyp2e1*-KO (*Cyp2e1*-BKO) mice to further establish the functional role of brain CYP2E1 in alcohol-mediated BBB disruption and neurodegeneration. Finally, to complement these molecular and cellular analyses, we conducted behavioral tests assessing cognitive function and motor coordination to determine the impact of CYP2E1 on neurocognitive and motor performance.

These results represent the first mechanistic demonstration of the causal role of CYP2E1 in alcohol-mediated BBB disruption and neurodegeneration with cognitive impairment. Specifically, CYP2E1 promotes oxidative PTMs, including nitration and ubiquitin conjugation, followed by TJ/AJ degradation, leading to BBB disruption and neurocognitive deficits. Our findings suggest CYP2E1 as a potential therapeutic target for preventing alcohol-mediated BBB disruption and neurodegeneration.

## Results

### Increased hippocampal neurodegeneration, CYP2E1 induction, protein nitration, and BBB disruption in human AUD brains

Neurodegeneration is a neuropathological hallmark of ARBD, a severe neurological complication of AUD. To investigate the cellular and molecular basis of ARBD, we examined post-mortem hippocampal specimens from AUD individuals and apparently normal controls. The specimens were obtained from two independent cohorts: the Commonwealth of Australia (n=15/group) and the Republic of Korea (n=5-6/group) (Suppl. Tables 1 and 2). Confocal analysis with Fluoro-Jade C (FJC) staining for damaged neurons revealed prominent hippocampal neurodegeneration in AUD individuals compared with the controls (Fig. 1A, C and Extended Fig. 1). For the first time, we demonstrate a marked increase in 3-nitrotyrosine (3-NT) signals in the hippocampus of AUD individuals (Fig. 1B, D and Extended Fig. 1), implicating elevated protein nitration as a novel neuropathological hallmark of ARBD and a key factor in alcohol-induced neurodegeneration.

**Figure 1:**
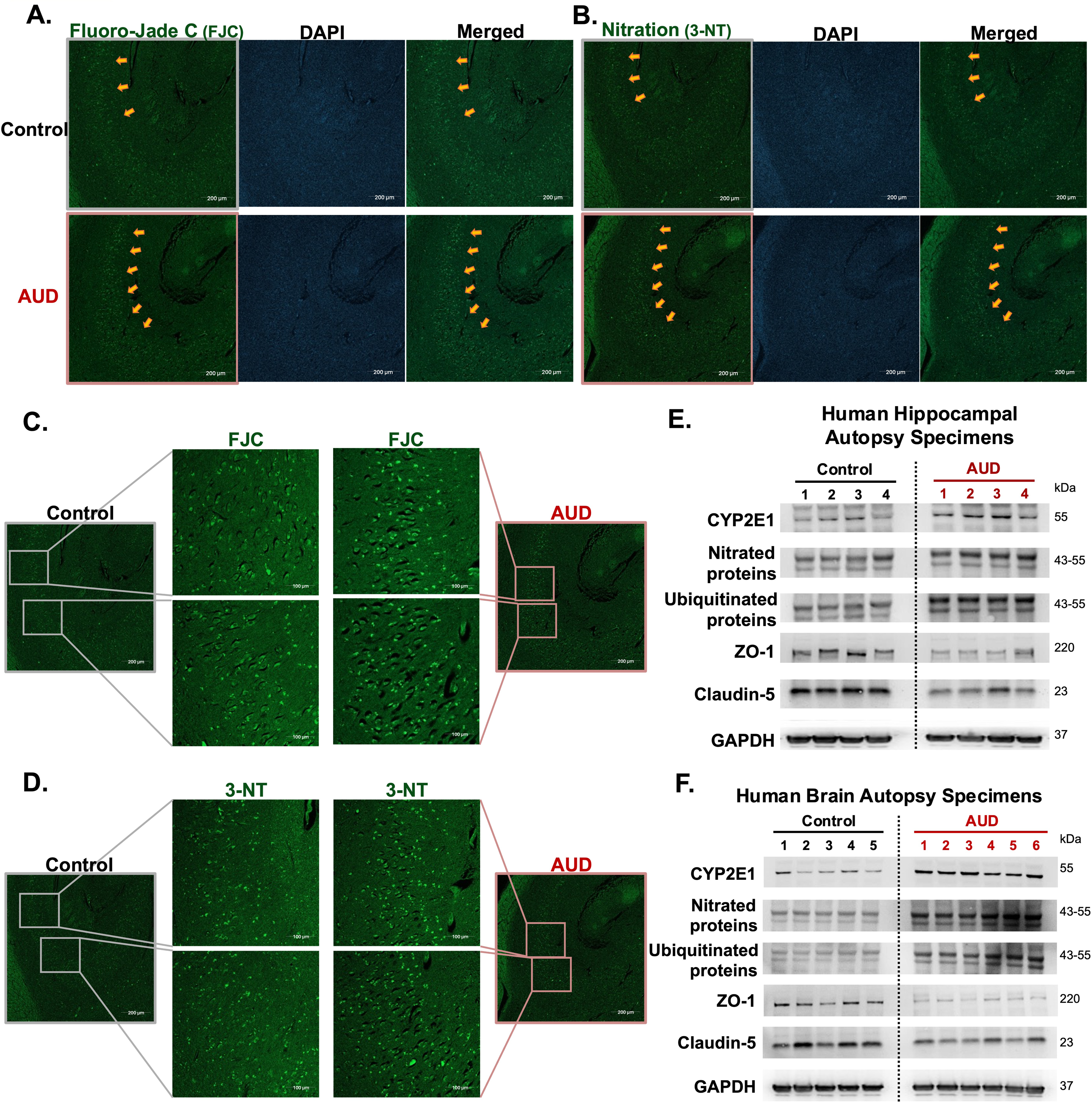
Increased hippocampal neurodegeneration, CYP2E1 induction, protein nitration, and BBB disruption in human AUD brains. (**A - B**) Representative immunofluorescence images of Fluoro-Jade C (FJC) and 3-nitrotyrosine (3-NT) staining showing degenerating neurons (orange arrows) in hippocampal sections (10x magnification) from control and AUD individuals, respectively. (**C - D**) Higher-magnification (20x) images of FJC-stained hippocampal neurons and 3-NT immunofluorescence from control and AUD individuals, confirming increased neurodegeneration and protein nitration in AUD, respectively. (**E - F**) Representative immunoblots of hippocampal lysates from human brain and hippocampal specimens showing elevated CYP2E1, nitrated proteins, and ubiquitinated proteins, alongside reduced BBB TJ/AJs, including ZO-1 and Claudin-5, in AUD individuals compared to controls. GAPDH served as the loading control.

Immunoblot analyses from both cohorts revealed a consistent molecular signature in AUD (Fig. 1E–F and Extended Fig. 1). Expression of CYP2E1, the major alcohol-inducible enzyme generating oxidative stress and PTMs, was elevated in AUD individuals relative to the controls. This elevated CYP2E1 was accompanied by increased oxidative PTMs, including protein nitration and ubiquitination, indicating activation of ubiquitin-dependent proteolysis pathways. Concurrently, the levels of BBB TJ/AJs, including ZO-1 and Claudin-5, were markedly reduced, indicating structural compromise of the BBB. The consistency of these findings across two independent human cohorts establishes CYP2E1 induction, oxidative PTMs, and BBB disruption as molecular hallmarks of ARBD. These findings led to a mechanistic investigation into the causal role of CYP2E1 in alcohol-induced BBB disruption and neurodegeneration with cognitive impairment in experimental models.

### Proteomic profiling of human BBB nitrated proteins reveals BBB TJ/AJs as major nitrated proteins in human AUD brains

Having identified increased protein nitration and ubiquitination, along with reduced BBB TJ/AJ levels, in AUD hippocampi (Fig. 2A), we next sought to determine which BBB proteins are nitrated and subsequently undergo ubiquitin-dependent degradation, leading to BBB disruption. Thus, we isolated BBB microvascular endothelial cells from post-mortem human brain specimens, purified the nitrated proteins, and performed the first MS-based proteomic analysis of BBB nitrated proteins (Fig. 2B). While previous proteomic studies have characterized BBB dysfunction through global protein analyses^17–19^, none have isolated and profiled nitration-specific proteomic changes at the human BBB endothelial cell levels. Here, we present the first MS-based proteomic characterization of nitrated BBB endothelial proteins in AUD people compared to controls.

**Figure 2:**
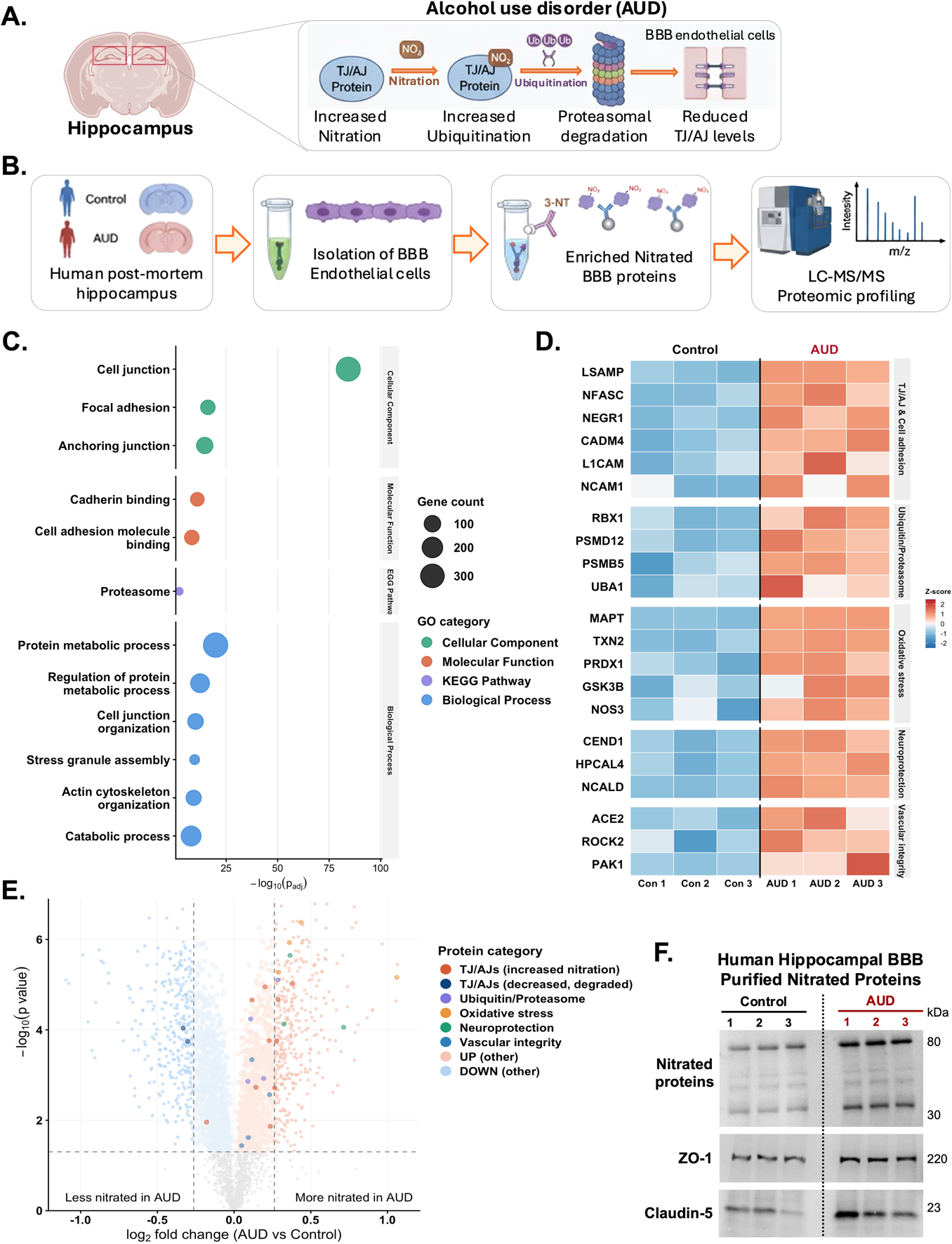
Proteomic profiling of human BBB nitrated proteins reveals BBB TJ/AJs as major nitrated proteins in human AUD brains. (**A**) Schematic of the proposed mechanism whereby alcohol-induced CYP2E1 promotes nitration, ubiquitination, proteasomal degradation, and loss of BBB TJ/AJ proteins in AUD. (**B**) Experimental workflow for MS-based proteomic profiling of BBB nitrated proteins. (**C**) Gene Ontology (GO) and KEGG pathway enrichment dot plot of the BBB nitrated proteome. Dot size represents gene count, and color indicates GO category. (**D**) Heatmap of BBB nitration intensities from Control and AUD groups. Blue indicates low and red indicates high nitration intensity. (**E**) Volcano plot of all 2,421 identified proteins, with log₂ fold change (AUD vs. Control) on the x-axis and −log₁₀(p-value) on the y-axis. Dashed lines indicate fold change (±1.2) and significance (p=0.05) thresholds. (**F**) Representative immunoblots of purified nitrated proteins from human BBB fractions confirming elevated total BBB nitrated proteins and TJ/AJ nitration, including ZO-1 and Claudin-5, in AUD individuals compared to controls.

Proteomic profiling identified 362 proteins with significantly elevated nitration in AUD brains compared to controls (Fig. 2C-E). The most prominently nitrated proteins included BBB junctional and adhesion proteins (TJ/AJ), as well as proteins involved in ubiquitin/proteasome, oxidative stress, neuroprotection, and vascular integrity (Fig. 2D-E). Gene Ontology (GO) enrichment analysis revealed significant enrichment of proteins relevant to BBB structure and function (Fig. 2C), including cell junction (−log₁₀p=84.3), focal adhesion (−log₁₀p=16.1), anchoring junction (−log₁₀p=14.6), and cadherin binding (−log₁₀p=11.0), confirming that BBB TJ/AJs are major targets of nitration in AUD. Biological process and KEGG Pathway analysis revealed enrichment of actin cytoskeleton organization (−log₁₀p=9.2), catabolic process (−log₁₀p=7.9), and proteasome pathway (−log₁₀p=2.2), further supporting nitration-driven ubiquitin-dependent proteasomal degradation of BBB TJ/AJs in AUD. To validate these proteomic findings, immunoblot analysis of purified nitrated proteins from human BBB endothelial cells confirmed significantly elevated nitration of TJ/AJs, including ZO-1 and Claudin-5, in AUD compared to controls (Fig. 2F and Extended Fig. 1). Overall, these findings establish BBB TJ/AJ proteins as prominent targets of protein nitration in AUD brains, with nitration-induced proteasomal degradation representing a key mechanism of BBB disruption in ARBD.

### CYP2E1 deletion protects against alcohol-induced hippocampal neurodegeneration, protein nitration, and cognitive impairment in mice

To investigate the causal role of CYP2E1 in ARBD and BBB disruption, we employed WT and global *Cyp2e1*-KO mice subjected to binge alcohol (ethanol) exposure or dextrose as isocaloric controls (Extended Fig. 2A). Consistent with observations in human AUD brains, alcohol-exposed WT mice exhibited progressive hippocampal neurodegeneration in a dose-dependent manner, as evidenced by FJC staining (Fig. 3A and Extended Fig. 2B,D). Similarly, 3-NT signals were elevated from the first alcohol dose and further amplified with additional alcohol doses in WT mice (Fig. 3B and Extended Fig. 2C,D), mirroring the increased protein nitration observed in human AUD hippocampi. Importantly, both neurodegeneration and protein nitration were markedly attenuated or abolished in alcohol-exposed *Cyp2e1*-KO counterparts (Fig. 3A–B), demonstrating that CYP2E1 is required for alcohol-induced protein nitration and neurodegeneration. Immunofluorescence analysis confirmed the absence of CYP2E1 in the hippocampus of *Cyp2e1*-KO mice (Fig. 3C).

**Figure 3:**
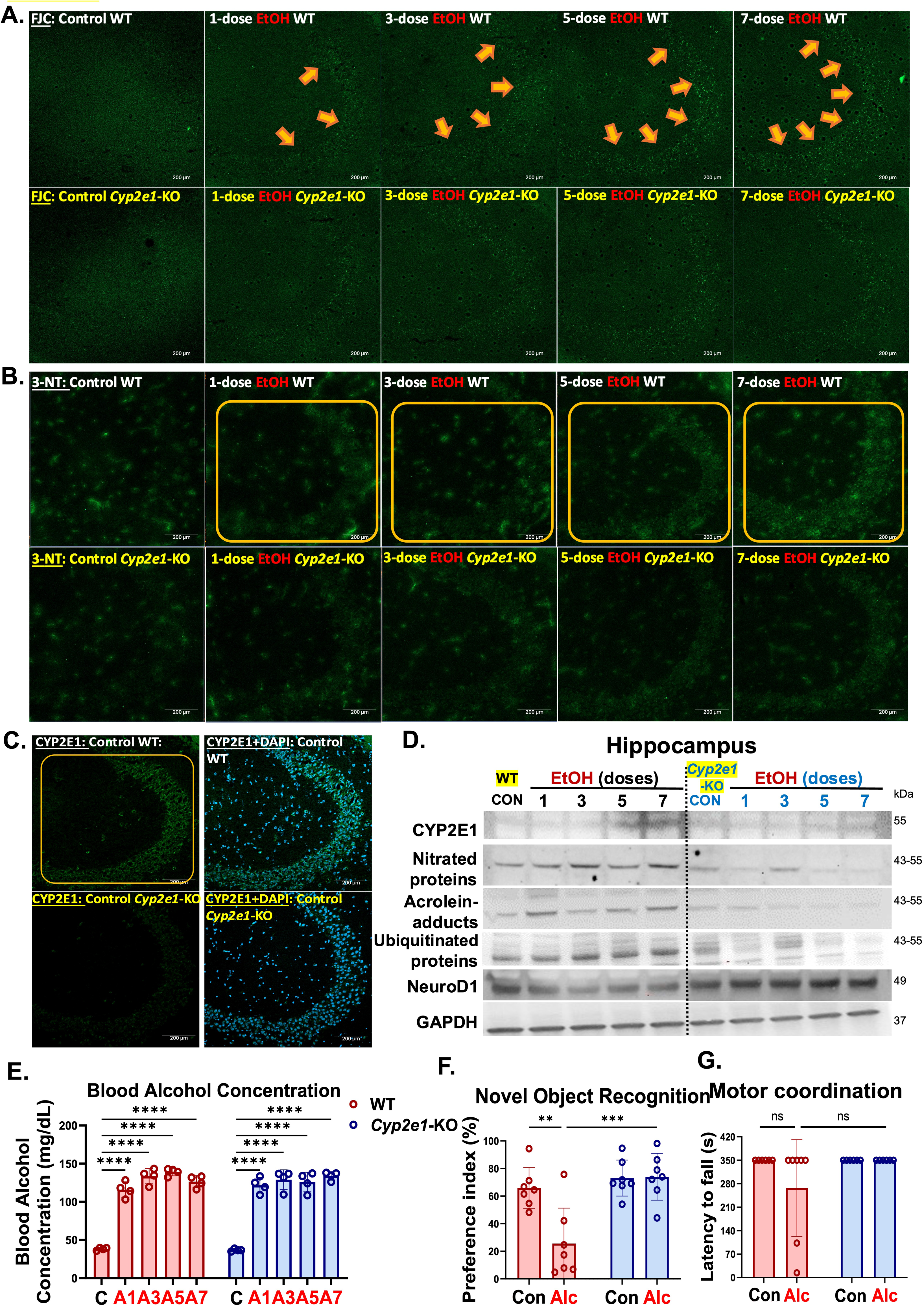
CYP2E1 deletion protects against alcohol-induced hippocampal neurodegeneration, protein nitration, and cognitive impairment. (**A - B**) Representative FJC and 3NT immunofluorescence images of hippocampal sections from WT and *Cyp2e1*-KO mice treated with dextrose (control) or alcohol (ethanol 5 g/kg/dose) for 1, 3, 5, or 7 doses, respectively. Orange arrows indicate FJC-positive degenerating neurons, and yellow boxes highlight elevated protein nitration. (**C**) Representative CYP2E1 immunofluorescence with DAPI co-staining in hippocampal sections from control WT and *Cyp2e1*-KO mice, confirming CYP2E1 deletion. (**D**) Representative immunoblots of hippocampal lysates from WT and *Cyp2e1*-KO mice, showing upregulated CYP2E1, nitrated proteins, acrolein adducts, and ubiquitinated proteins, and downregulated NeuroD1 in WT but not in *Cyp2e1*-KO mice. GAPDH served as the loading control. (**E**) Blood alcohol concentrations (mg/dL) confirm comparable alcohol exposure between WT and *Cyp2e1*-KO mice. (**F**) Novel object recognition test preference index (%) shows cognitive impairment in alcohol-exposed WT mice that was absent in *Cyp2e1*-KO mice. (**G**) Rotarod motor coordination test showing latency to fall (seconds) with no significant difference (NS) between WT and *Cyp2e1*-KO mice. Data represent mean ± SD; **p < 0.01, ***p < 0.001, and ****p < 0.0001.

Immunoblot analyses further revealed upregulation of CYP2E1 and its associated oxidative PTMs, including protein nitration, acrolein adducts, and ubiquitination, alongside downregulation of NeuroD1 neurogenesis marker in alcohol-exposed WT hippocampi. These alcohol-induced changes in WT mice were markedly diminished or absent in *Cyp2e1*-KO mice (Fig. 3D and Extended Fig. 2E). Notably, blood alcohol concentrations were similar between WT and *Cyp2e1*-KO mice (Fig. 3E), indicating that the observed neuropathological differences were due to CYP2E1-related oxidative PTMs rather than differential alcohol exposure or concentrations. To translate these molecular findings into functional outcomes, we assessed neurobehavioral performance. Cognitive dysfunction assessed by the novel object recognition (NOR) test was observed in alcohol-exposed WT mice, whereas *Cyp2e1*-KO mice were cognitively protected (Fig. 3F), establishing CYP2E1 as a key mediator of alcohol-induced cognitive impairment. In contrast, motor coordination assessed by the rotarod test showed that alcohol exposure slightly decreased locomotor function in WT mice despite a statistically insignificant difference (Fig. 3G), confirming that alcohol-induced cognitive impairment likely occurs independently of motor dysfunction.

As NOX2 has been proposed as an alternative source of oxidative stress in alcohol-related brain injury, we further evaluated the specific contribution of CYP2E1 in ARBD by comparing neuropathological outcomes of alcohol exposure (3 and 7 doses) among WT, *Cyp2e1*-KO, and *Nox2*-KO mice. FJC staining revealed that alcohol-exposed *Nox2*-KO mice exhibited hippocampal neurodegeneration comparable to the WT mice, without significant differences in FJC signal intensity. In contrast, little or no neurodegeneration was observed in alcohol-exposed *Cyp2e1*-KO mice (Extended Fig. 3A-C). Consistently, the levels of oxidative PTMs, including protein nitration, acrolein adducts, and ubiquitination, were similarly elevated in both alcohol-exposed WT and *Nox2*-KO hippocampi, but largely absent in *Cyp2e1*-KO mice (Extended Fig. 3D-E). Overall, these findings demonstrate that CYP2E1, rather than NOX2, is the primary source of oxidative PTMs underlying neurodegeneration and BBB disruption in our model of ARBD.

### CYP2E1 promotes alcohol-induced BBB disruption and BBB TJ/AJ protein nitration and ubiquitination

Having confirmed that CYP2E1 is critical in promoting hippocampal neurodegeneration and protein nitration in alcohol-exposed WT mice, we next examined the functional integrity of the BBB by focusing on TJ/AJs essential for maintaining BBB integrity and cerebral homeostasis. Immunofluorescence and immunoblot analyses revealed that alcohol exposure reduced the levels of BBB TJ/AJs, including ZO-1 and E-cadherin, in WT mice (Fig. 4A–B and Extended Fig. 1). These damaging effects were markedly attenuated in alcohol-exposed *Cyp2e1*-KO mice, demonstrating that CYP2E1 is required for alcohol-induced BBB junctional disruption. To further elucidate the molecular mechanism underlying TJ/AJ loss, we performed co-immunoprecipitation of BBB TJ/AJs, including ZO-1 and Claudin-5, from purified BBB fractions, followed by immunoblot analysis for oxidative PTMs. The results showed that alcohol caused direct nitration and ubiquitination of ZO-1 and Claudin-5 in WT mice but not *Cyp2e1*-KO mice (Fig. 4C and Extended Fig. 1), indicating that CYP2E1 promotes nitration and subsequent ubiquitin-dependent degradation of BBB TJ/AJ proteins.

**Figure 4:**
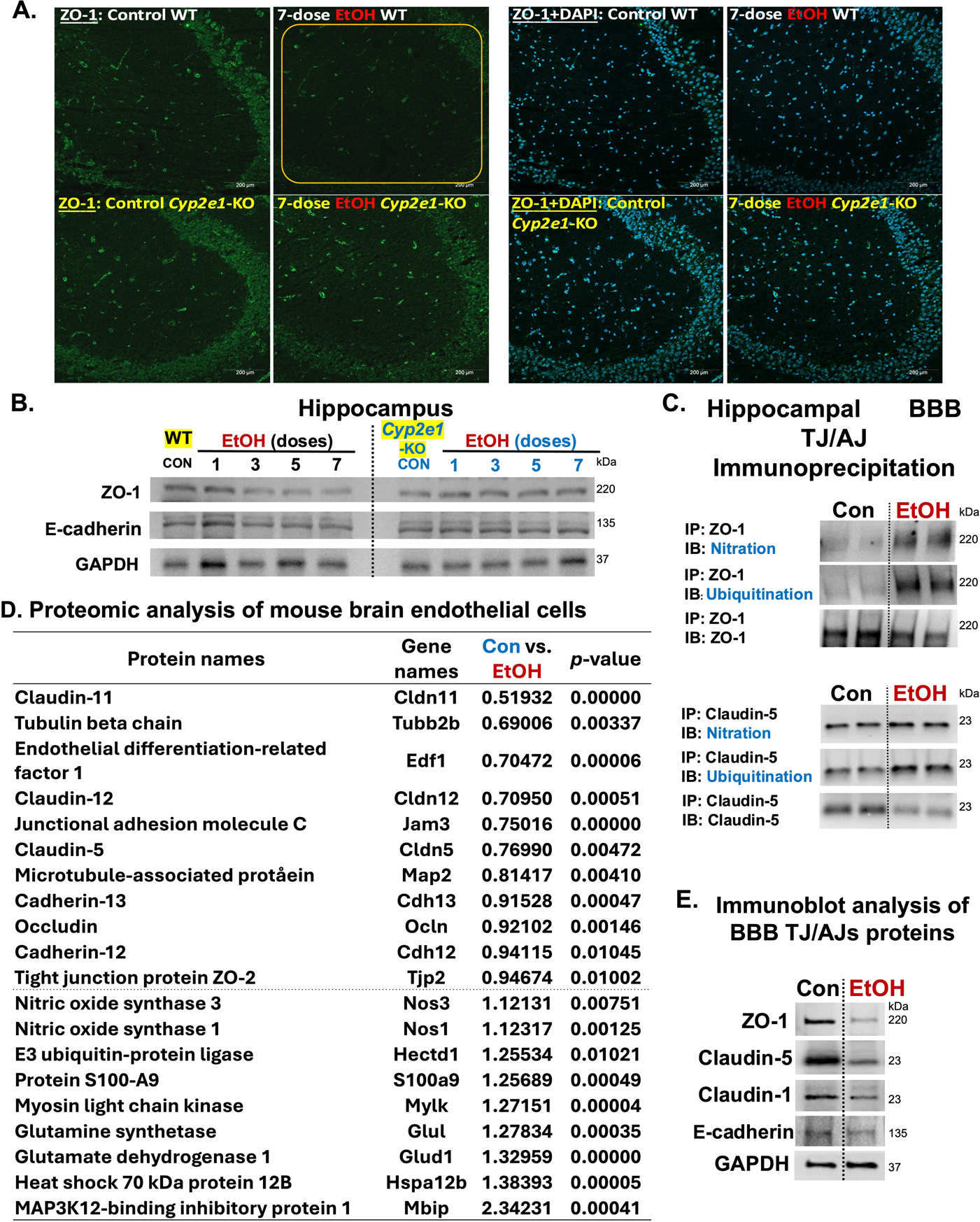
CYP2E1 promotes alcohol-induced BBB disruption and BBB TJ/AJ protein nitration and ubiquitination. (**A**) Representative BBB ZO-1 immunofluorescence images with DAPI co-staining in hippocampal sections from WT and *Cyp2e1*-KO mice, showing alcohol-reduced ZO-1 in WT mice but not in *Cyp2e1*-KO mice. (**B**) Representative immunoblots of hippocampal lysates from WT and *Cyp2e1*-KO mice, showing alcohol-decreased ZO-1 and E-cadherin in WT but not *Cyp2e1*-KO mice. GAPDH served as the loading control. (**C**) Co-immunoprecipitation (IP) of ZO-1 and Claudin-5 from purified hippocampal BBB fractions, followed by immunoblot (IB) analysis for nitration and ubiquitination. (**D**) Table of proteins identified by MS-based proteomic analysis of purified BBB TJ/AJs from alcohol-exposed WT mice compared to controls. (**E**) Representative immunoblots of purified BBB TJ/AJs from control and alcohol-exposed mice, confirming proteomic findings. GAPDH served as the loading control.

To identify BBB protein alterations after alcohol exposure, we isolated hippocampal BBB endothelial cells from WT mice exposed to binge alcohol or dextrose control, purified TJ/AJ proteins^20^, and performed MS-based proteomic analysis. While previous reports^9,21^ have characterized BBB dysfunction primarily through immunoblot analysis of individual TJ/AJ proteins, here, we present the first MS-based proteomic characterization of purified BBB TJ/AJs, revealing a broad proteomic analysis of altered BBB TJ/AJs underlying BBB disruption (Fig. 4D). Quantitative proteomics revealed downregulation of BBB TJ/AJs alongside upregulation of proteins associated with nitration, ubiquitin-dependent proteolysis, and cellular injury (Fig. 4D). These proteomic findings were validated by immunoblot analysis of ZO-1, Claudin-5, Claudin-1, and E-cadherin in the purified BBB fractions (Fig. 4E and Extended Fig. 1). Collectively, these data illustrate that CYP2E1-induced nitration and ubiquitin-dependent degradation of BBB TJ/AJs in alcohol-exposed mice, resulting in BBB disruption and neurodegeneration.

### Brain-specific CYP2E1 deletion protects against alcohol-induced neurodegeneration, BBB disruption, and cognitive impairment in mice

To establish the brain-specific role of CYP2E1 in alcohol-mediated BBB disruption and neurodegeneration, we generated brain-specific *Cyp2e1*-KO (*Cyp2e1*-BKO) mice via crossing *Cyp2e1*-floxed (WT^fl^) with CaMKIIα-Cre mice. *Cyp2e1*-BKO mice and their respective WT^fl^ controls were subjected to binge alcohol exposure at 3 and 7 doses (Fig. 5A). Alcohol exposure increased neurodegeneration, as evidenced by FJC staining, progressively from 3 to 7 doses in WT^fl^ mice (Fig. 5B and Extended Fig. 1). In contrast, *Cyp2e1*-BKO mice showed little or no neurodegeneration, like that of the global *Cyp2e1*-KO mice. Consistently, 3-NT immunofluorescence confirmed elevated protein nitration in alcohol-treated WT^fl^ mice but absent or markedly reduced in the *Cyp2e1*-BKO mice (Fig. 5C and Extended Fig. 1). These results were supported by immunoblot analysis showing alcohol-induced upregulation of protein nitration and reduction of BBB TJ/AJs, including ZO-1 and Claudin-5, in WT^fl^ but not *Cyp2e1*-BKO mice (Fig. 5D and Extended Fig. 1). To complement these molecular analyses, cognitive function was evaluated via the NOR test. Alcohol-exposed WT^fl^ mice exhibited significant cognitive impairment, whereas *Cyp2e1*-BKO mice were cognitively protected (Fig. 5E). Overall, these findings establish brain-specific CYP2E1 as a major driver of alcohol-induced oxidative PTMs, BBB TJ/AJ degradation, and cognitive impairment in ARBD.

**Figure 5:**
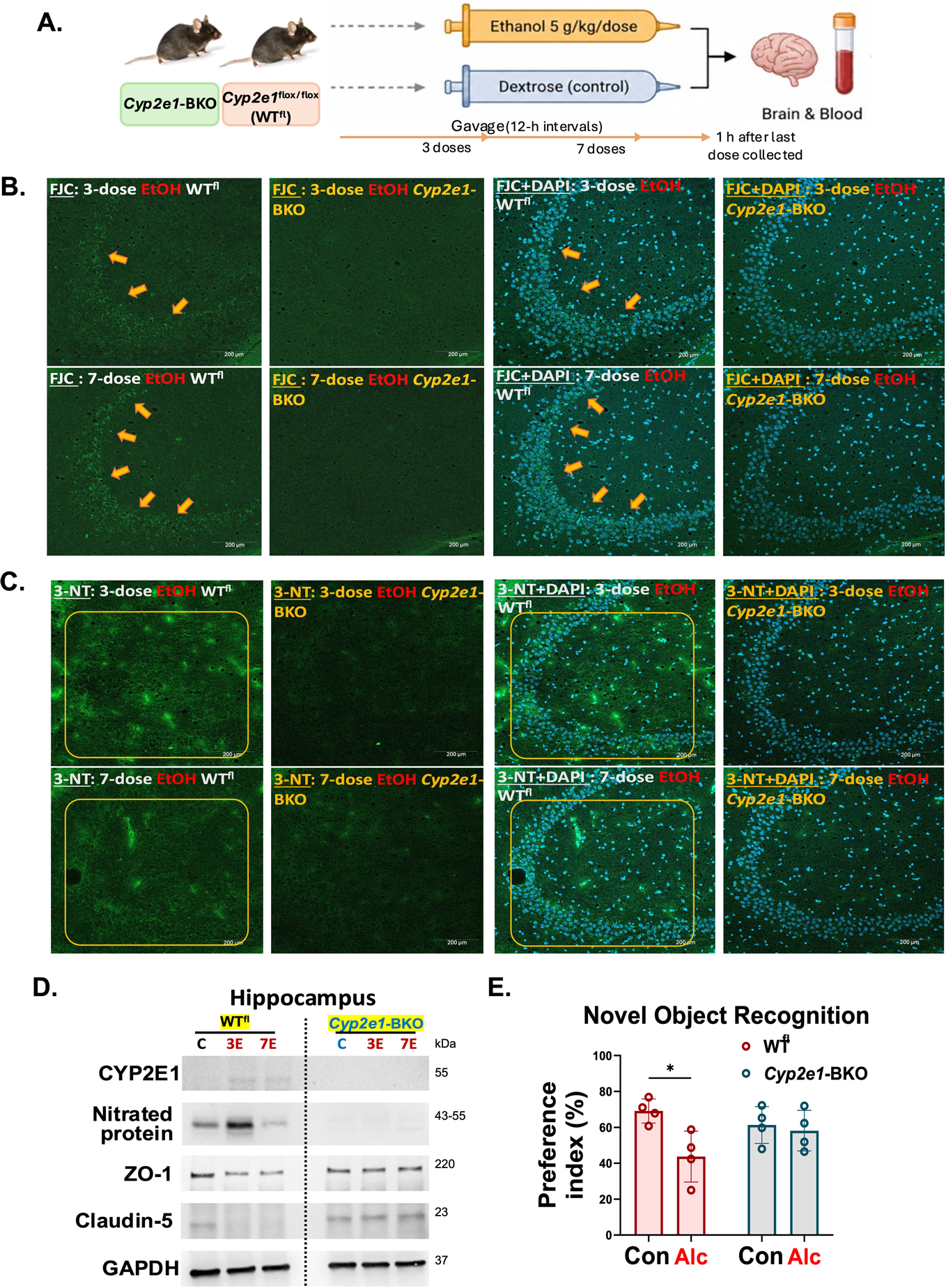
Brain-specific CYP2E1 deletion protects against alcohol-induced neurodegeneration, BBB disruption, and cognitive impairment. (**A**) Schematic of experimental alcohol exposure for *Cyp2e1*-BKO and *Cyp2e1*^flox/flox^ (WT^fl^) mice. (**B - C**) Representative FJC and 3-NT immunofluorescence images with DAPI co-staining from hippocampal sections of *Cyp2e1*-floxed (WT) and brain-specific *Cyp2e1*-KO (*Cyp2e1*-BKO) mice, showing elevated neurodegeneration (orange arrows) and protein nitration (yellow boxes) in WT^fl^ but not *Cyp2e1*-BKO mice, respectively. (**D**) Representative immunoblots of hippocampal lysates from WT^fl^ and *Cyp2e1*-BKO mice, showing alcohol-induced upregulation of CYP2E1 and nitrated proteins, and reduction of BBB TJ/AJs, including ZO-1 and Claudin-5, that were absent in *Cyp2e1*-BKO mice. GAPDH served as the loading control. (**E**) Novel object recognition test preference index (%) shows cognitive impairment in alcohol-exposed WT^fl^ mice that was absent in *Cyp2e1*-BKO mice. Data represent mean ± SD; *p < 0.05.

### CYP2E1 inhibition prevents neuronal and BBB microvascular endothelial cells from alcohol-induced cell damage

To complement the findings from human autopsy brain specimens and preclinical mouse models, we examined the direct effects of CYP2E1 inhibition on alcohol-induced cell damage in murine neuronal Neuro-2a (N2a) cells and human cerebral microvascular endothelial (hCMEC) cells. N2a cells, a neuroblastoma-derived neuronal cell line widely used in neurotoxicity research, were pretreated with the CYP2E1 inhibitor chlormethiazole (CMZ) at 20 and 40 µM, or N-acetylcysteine (NAC), an antioxidant and CYP2E1 suppressor^22^, as a positive control at 1 and 2 mM, and then exposed to alcohol (ethanol) at 12.5, 25, and 50 mM (Extended Fig. 4A–C). Both CMZ and NAC significantly attenuated alcohol-induced cell death from all alcohol concentrations, although a concentration-dependent effect was not observed, potentially reflecting the known resistance of immortalized neuroblastoma cell lines to alcohol toxicity relative to primary neurons (Extended Fig. 4A–C). Based on these results, CMZ at 20 µM and ethanol at 12.5 mM were selected for subsequent hCMEC experiments. In a separate experiment, hCMEC cells were pretreated with CMZ at 20 µM and then exposed to 12.5 mM of alcohol to examine CYP2E1-mediated changes in human BBB endothelial cells (Extended Fig. 4D). Alcohol exposure elevated CYP2E1 and protein nitration while reducing BBB TJ/AJs, including ZO-1 and Claudin-5, in hCMEC cells, and these changes were prevented by CYP2E1 inhibitor CMZ pretreatment (Extended Fig. 4E). Collectively, these *in vitro* findings confirm that CYP2E1 directly promotes alcohol-induced oxidative PTMs and damages neuronal and BBB endothelial cells, further strengthening its causal role in alcohol-induced neurodegeneration and BBB dysfunction.

## Discussion

Alcohol-related brain damage (ARBD) represents a spectrum of alcohol-induced neuropathological changes, including hippocampal and cortical neurodegeneration, white matter atrophy, and progressive cognitive impairment, mediated by neurotoxic effects of alcohol and its metabolites^23,24^. The underlying mechanisms are diverse, involving oxidative stress, neuroinflammation, and altered proteostasis, leading to neuronal injury and death^25,26^, though the origin of oxidative stress in the brain remains incompletely defined. CYP2E1 is the principal alcohol-inducible oxidative metabolizing enzyme expressed across brain regions vulnerable to ARBD, including the hippocampus and cortex, and in BBB microvascular endothelial cells. It generates oxidative stress and PTMs, impairing neuronal and vascular proteins and potentially disrupting BBB integrity, leading to neurodegeneration^13,25,27^. While catalase is known to be involved in brain ethanol oxidation, it is not alcohol-inducible and does not generate oxidative PTMs as CYP2E1 does^13,25,27^. Therefore, the present study focuses on CYP2E1 as the inducible, oxidative PTM-generating enzyme most directly relevant to BBB disruption and ARBD. Despite this knowledge, the causal role of CYP2E1 in ARBD and BBB disruption, and the underlying mechanisms, have not been established.

Here, we demonstrate that CYP2E1 is a primary contributor to ARBD, promoting nitration of BBB TJ/AJs, leading to BBB disruption, hippocampal neurodegeneration, and cognitive impairment. By integrating human post-mortem brain tissues with global and brain-specific *Cyp2e1*-KO mouse models alongside the first demonstration of mass spectrometry-based proteomic characterization of human BBB nitrated proteins and mouse BBB TJ/AJs, and *in vitro* mechanistic studies, we establish the mechanisms underlying CYP2E1-induced BBB disruption and ARBD. These findings identify CYP2E1 as a critical molecular target for therapeutic intervention in alcohol-associated BBB disruption and neurodegeneration.

Our analysis of post-mortem hippocampal specimens from two independent AUD cohorts revealed a consistent elevation in CYP2E1 levels, increased oxidative PTMs, including protein nitration and ubiquitination, with markedly reduced BBB TJ/AJs ZO-1 and Claudin-5, together with prominent hippocampal neurodegeneration. These findings are consistent with prior neuropathological studies of ARBD showing hippocampal and prefrontal cortical injury with brain atrophy in alcohol-exposed rodents and AUD individuals^23,24^.

Protein nitration, identified by the accumulation of 3-nitrotyrosine (3-NT) modified proteins, is a well-established marker of oxidative PTMs^25,26^. Increased protein nitration has been documented as an early event in neurodegenerative diseases, such as Alzheimer’s and Parkinson’s diseases, where it impairs protein function and accelerates cell death^25,26^. Here, we demonstrate for the first time that hippocampal 3-NT accumulation is a previously unrecognized molecular hallmark of human ARBD, validated in two independent human cohorts. The elevated CYP2E1, nitration, and ubiquitination, with reduced BBB TJ/AJs, indicate that CYP2E1-mediated oxidative PTMs initiate a downstream proteolytic cascade. Specifically, nitration renders TJ/AJs susceptible to ubiquitin-dependent degradation, thereby compromising BBB integrity and contributing to neurodegeneration.

Our human BBB nitration proteomic analysis provides a mechanistic link between oxidative PTMs and BBB disruption in AUD. While prior proteomic studies characterized the global BBB and brain proteome without addressing PTMs^17–19^, our mass-spectral data demonstrate that BBB proteins are selectively targeted by nitration, revealing a previously unrecognized mechanism of BBB disruption. Protein nitration of BBB endothelial proteins, identified here for the first time in AUD, extends prior reports of nitration-mediated neuronal injury in Alzheimer’s and Parkinson’s diseases^28,29^, suggesting that nitration impacts both neuronal and neurovascular compartments. Notably, junctional and adhesion proteins were the most prominently nitrated, consistent with prior studies that cell adhesion complexes are highly sensitive to oxidative modifications and are critical determinants of BBB integrity^21^. Our GO enrichment analysis supports that nitration promotes protein destabilization and ubiquitin-dependent degradation^30,31^ with enrichment in vascular and cytoskeletal pathways, linking oxidative PTMs to BBB disruption. Together, these findings indicate that CYP2E1-mediated nitration targets BBB TJ/AJs, promoting proteasomal degradation and contributing to BBB disruption and neurodegeneration in AUD.

Global *Cyp2e1*-KO mice were protected from alcohol-induced hippocampal neurodegeneration, protein nitration, BBB disruption, and cognitive impairment. These alcohol-mediated damages were present from the first alcohol dose and worsened in a dose-dependent manner in WT mice. These findings advance prior correlative reports of alcohol-induced brain CYP2E1 upregulation^13,27^ to causally establish CYP2E1 as a primary driver of alcohol-induced neurodegeneration and BBB disruption. Equivalent blood alcohol concentrations between mouse strains confirm that the neuroprotective effects in *Cyp2e1*-KO mice reflect CYP2E1-mediated oxidative PTMs and injury rather than differential alcohol exposure or concentrations. Cognitive impairment, assessed by the NOR test, was absent in *Cyp2e1*-KO mice, indicating that CYP2E1 mediates both molecular neurotoxicity and functional cognitive deficits in ARBD. Motor performance on the accelerating rotarod test was comparable between genotypes, providing further evidence that cognitive impairment likely occurs independently of motor dysfunction, consistent with hippocampal-dependent memory deficits.

NOX2 has been proposed as another source of oxidative stress in alcohol-related brain injury. Prior studies showed that chronic alcohol induces NOX2 in rodent brains and AUD post-mortem brains, which correlate with neurodegeneration^15,16^. However, our genetic comparison using *Nox2*-KO mice revealed that these animals exhibit hippocampal neurodegeneration and oxidative PTMs comparable to alcohol-treated WT mice. This contrasts with the significant protection observed in *Cyp2e1*-KO mice, establishing CYP2E1 as the primary source of oxidative PTMs underlying alcohol-induced ARBD in our exposure models. These findings are consistent with evidence that CYP2E1-mediated alcohol metabolism in primary human neurons activates NOX and inducible nitric oxide synthase, identifying CYP2E1 as the upstream initiator of reactive oxygen and nitrogen species generation^32^.

At the BBB level, *Cyp2e1*-KO mice were protected from alcohol-decreased TJ/AJs, including ZO-1, E-cadherin, and Claudins. Co-immunoprecipitation from purified mouse BBB endothelial fractions demonstrated that CYP2E1 promotes nitration and ubiquitination of TJ/AJs, including ZO-1 and Claudin-5, and these changes were absent in *Cyp2e1*-KO mice. MS-based proteomics analysis of purified mouse BBB endothelial cells confirmed downregulation of several TJ/AJs and upregulation of nitration, ubiquitin-dependent proteolysis, and cellular injury markers in alcohol-exposed WT mice. These data indicate that CYP2E1-mediated nitration destabilizes BBB TJ/AJs, promoting ubiquitin-dependent degradation and barrier disruption. This is consistent with broader evidence that other TJ/AJ PTMs, such as phosphorylation, acetylation, and oxidation, can regulate BBB permeability in other pathological states^9,33–35^.

Brain-specific *Cyp2e1*-KO (*Cyp2e1*-BKO) mice were protected from alcohol-induced hippocampal neurodegeneration, BBB TJ/AJ loss, and cognitive impairment. This brain specificity confirms that brain CYP2E1 intrinsically promotes ARBD via local generation of oxidative PTMs. BBB disruption is also a well-recognized feature of various neurodegenerative diseases, including Alzheimer’s and Parkinson’s disease, ischemic stroke, and HIV-associated neurocognitive disorders, where increased oxidative PTMs and BBB TJ/AJ loss accompany neurodegeneration^6,36^. The shared vulnerability of BBB TJ/AJs to oxidative PTMs-mediated degradation across these conditions raises the possibility that CYP2E1-mediated protein nitration contributes more broadly to BBB disruption in neurological disorders, warranting further investigation.

Our translational findings from human post-mortem brain tissues to mouse models were further supported by *in vitro* studies in neuronal N2a cells and BBB hCMEC cells. CMZ-mediated CYP2E1 inhibition attenuated alcohol-induced neuronal and BBB endothelial cell death and prevented alcohol-induced elevation of CYP2E1 and protein nitration, thereby preserving BBB TJ/AJ integrity. NAC, an antioxidant positive control, similarly protected neuronal and BBB endothelial cells by scavenging reactive oxygen and nitrogen species generated downstream of CYP2E1 activation, supporting the critical role of CYP2E1-mediated oxidative PTMs in alcohol-induced BBB disruption. Together, these data establish CYP2E1 as a primary driver of alcohol-induced neuronal injury and BBB disruption.

Several limitations should be considered. First, while our human data are reproducible between cohorts, the cohort sizes are modest and require validation in larger populations. Immunoblot analyses with the pooled samples of the Australian cohort were performed due to tissue constraints, which preclude assessment of individual variability. Second, although both male and female subjects and animals were included and no significant sex differences were identified, the study was not powered for sex-stratified analyses. Third, the CaMKIIα-Cre model targets projection neurons and some astrocytes but does not fully cover the BBB endothelial cells. Future endothelial cell-specific KO studies could further clarify the contribution of endothelial CYP2E1. Fourth, this study did not directly examine the contribution of neuroinflammation to CYP2E1-mediated ARBD, a direction for future investigation. Fifth, chronic drinking patterns in AUD may involve additional mechanisms that are not fully recapitulated by our binge model. Finally, CYP2E1 can produce acetaldehyde, which can form protein adducts and may contribute to neurodegeneration^37,38^. The relative contributions of ethanol versus acetaldehyde to CYP2E1-mediated BBB disruption remain to be determined and represent a mechanistic question for future studies.

In summary, this study reveals CYP2E1 as a primary mediator of alcohol-related BBB disruption and neurodegeneration. CYP2E1-induced nitration of BBB TJ/AJs triggers ubiquitin-dependent proteolysis, leading to BBB disruption, neurodegeneration, and cognitive impairment. This mechanism arises from local brain CYP2E1 induction and oxidative PTMs may broadly contribute to BBB disruption across neurological disorders. By integrating human post-mortem data, global and brain-specific KO mouse models, quantitative mass-spectral analyses, and *in vitro* mechanistic findings, targeting CYP2E1-mediated oxidative PTMs represents a viable therapeutic strategy to preserve BBB integrity and prevent neurodegeneration in AUD and related neurological conditions.

## Author Contributions

Conceptualization, WR and BJS; Methodology, WR and BJS; Validation, WR and BJS; Formal Analysis, WR; Investigation, WR; Resources, BJS and WR; Writing – Original Draft Preparation, WR; Writing – Critical Review & Editing, all authors; Supervision, BJS; Funding Acquisition, BJS. All authors have read and agreed to the publication of the final version of the manuscript.

## Acknowledgements

All authors are grateful to Dr. David Lovinger and Dr. Mariam Melkumyan for the valuable comments and showing the method of conducting the behavioral tests described in this study, respectively. We are also thankful to Dr. Jessie Lively for the mass-spectrometry and data analyses. This work was partially supported by the Intramural Research Fund (to BJS) of the National Institute on Alcohol Abuse and Alcoholism (NIAAA). The contribution of the NIH authors is considered works of the United States Government. The finding and conclusions presented in this paper are those of the authors and do not necessarily reflect the views of the NIH or the U.S. Department of Health and Human Services.

## Data Availability Statement

All data are kept in the lab and available upon request.

## Supplementary Information

### Materials and Methods

#### Human post-mortem brain specimens

Post-mortem brain and hippocampal specimens were obtained from individuals with AUD and apparently normal controls through a formal Tissue and Data Transfer Agreement with the New South Wales Brain Tissue Resource Centre (NSWBTRC; University of Sydney, Sydney, Australia; University TTA No. CT48143, Project No. PID0618; n = 15-16/group) and through formal collaboration with Seoul National University College of Medicine (Seoul, Republic of Korea; n = 5-6/group). Tissue procurement and research use were approved by the institutional review boards of the respective institutions and the National Institute on Alcohol Abuse and Alcoholism (NIAAA) and conducted in accordance with the Helsinki Declaration. AUD diagnosis was established based on DSM-5, tissue alcohol concentration, or police reports at the time of post-mortem tissue collections. Both male and female subjects were included. Demographic and clinical characteristics of all subjects are provided in Supplementary Tables 1 and 2, respectively.

#### Immunofluorescence of FJC: Human brain specimens

Human hippocampal sections were prepared from formalin-fixed paraffin-embedded (FFPE) post-mortem human brain specimens and cut at 10 µm. FJC staining was performed according to the manufacturer’s instructions (Histo-Chem Inc.). Briefly, brain sections were incubated in potassium permanganate solution, followed by FJC solution. Sections were then cleared in xylene and coverslipped with Fluoromount-G (Invitrogen). FJC-mediated fluorescence images were acquired using a confocal microscope (Carl Zeiss LSM 900, Oberkochen, Germany), as described^1^. Quantification of FJC-positive fluorescence was performed using ImageJ software (NIH). A consistent color threshold was applied to identify FJC-positive pixels, and the total fluorescence area and mean intensity above threshold were measured. The values were normalized to the control group mean and expressed as relative fluorescence intensity.

#### Immunofluorescence of 3-NT: Human brain specimens

Human hippocampal FFPE sections were deparaffinized and incubated overnight at 4 °C with a primary antibody against 3-nitrotyrosine (3-NT) (Abcam). Alexa Fluor 488-labeled goat anti-rabbit IgG (Thermo-Fisher) was used as the secondary antibody. Sections were coverslipped with Fluoromount-G (Invitrogen). Fluorescence images were acquired using a confocal microscope (Carl Zeiss LSM 900, Oberkochen, Germany). Quantification of 3-NT-positive fluorescence was performed using ImageJ software (NIH). A consistent color threshold was applied to identify 3-NT-positive pixels, and the total fluorescence area and mean intensity above threshold were measured. The values were normalized to the control group mean and expressed as relative fluorescence intensity.

#### Immunoblot analysis: Human brain specimens

Post-mortem human brain hippocampal specimens were homogenized in 1x RIPA buffer. Due to the limited availability of the post-mortem hippocampal tissues, protein lysates from 4 specimens were pooled per lane for immunoblot analysis. Equal amounts of proteins were separated by 10–15% SDS-PAGE and transferred to nitrocellulose membranes, as previously described^2–4^. Membranes were probed with the specific primary antibody against CYP2E1 (Abcam), 3-nitrotyrosine (Abcam), ZO-1 (Abcam), Claudin-5 (Invitrogen), ubiquitination (Cell Signaling), or GAPDH (Cell Signaling). Horseradish peroxidase (HRP)-conjugated goat anti-rabbit or anti-mouse IgG (Cell Signaling) was used as the secondary antibody. Protein bands were visualized using an iBright FL1500 imager. The immunoreactive band intensities were quantified by densitometry using ImageJ software (National Institutes of Health).

#### Brain BBB microvascular endothelial cell isolation: Human brain specimens

Brain microvascular endothelial cells were isolated from frozen post-mortem hippocampal specimens by following the method, as previously described^5^. Briefly, human brain specimens were homogenized using a GentleMAC Dissociator (Miltenyi Biotec). The homogenate was centrifuged at 3,200 *g* for 30 minutes at 4 °C and aliquoted for immunoaffinity purification of nitrated proteins, which were further subjected to mass spectrometry (MS)-based proteomic analysis, as described below.

#### Immunoaffinity purification of nitrated proteins: Human brain specimens

Nitrated proteins were immunopurified from brain BBB microvascular endothelial cell lysates using antibody-conjugated agarose affinity chromatography, as described^6^. Anti-3-NT antibody-conjugated agarose (Santa Cruz) was used to incubate the protein lysates. Nitrated protein eluates were collected on ice and stored at −80 °C until further analysis by mass spectrometry.

#### Mass spectrometry-based proteomic analysis: Human brain specimens

Quantitative mass spectrometric analyses of human brain BBB microvascular nitrated proteins from controls and AUD, along with bioinformatic studies, were conducted by Creative Proteomics (Shirley, NY, USA), as previously described^4^. The samples were treated with 10 mM TCEP (Tris(2-carboxyethyl) phosphine) at 56 °C for 1 h, followed by 20 mM IAA (iodoacetamide) at room temperature for 1 h. Trypsin was added and incubated at 37 °C overnight. The whole extracts were lyophilized and dissolved with 50 mM TEAB (triethylammonium bicarbonate). Then, anhydrous acetonitrile was added and incubated for 1 h, followed by 5% hydroxylamine for 15 min. Nanoflow UPLC: Ultimate 3000 nano UHPLC system was utilized (Thermo-Fisher Scientific, USA). The full scan was performed between 350-1 and 650 m/z at the resolution 120,000 at 200 Thomson (Th), the automatic gain control target for the full scan was set to 3e6. The MS/MS scan was operated in Top 15 mode using the following settings: resolution 30,000 at 200 Th; automatic gain control target 1e5; normalized collision energy at 32%; isolation window of 1.2 Th; dynamic exclusion 40 s. Raw MS data files were analyzed and searched against the Homo sapiens protein database using MaxQuant (2.1.0.0). The parameters were set as follows: the protein modifications were carbamidomethylation (C) (fixed), oxidation (M) (variable), TMT-16plex; trypsin enzyme specificity; 2 of maximum missed cleavages; 10 ppm of precursor ion mass tolerance, and 0.02 Da of MS/MS tolerance. Differentially expressed proteins from three different samples per group were identified by Student’s t-test for p-value calculations.

#### Proteomic data analysis and visualization

Quantitative proteomic data from MS-based analysis of nitrated human BBB proteins were processed and visualized using R (version 4.5.2; R Foundation for Statistical Computing). Proteins were classified as differentially expressed nitrated proteins (DEPs) based on thresholds of fold change ≥1.2 or ≤0.83 (AUD vs. control) with a statistically significant p-value < 0.05. Volcano plots were generated using ggplot2 and ggrepel packages. Proteins of biological interest were labeled using predefined gene lists. Gene Ontology (GO) and KEGG pathway enrichment analyses were performed using g:Profiler (https://biit.cs.ut.ee/gprofiler), using g:SCS method. Enrichment results were imported into R and visualized as dot plots using ggplot2 and forcats. Heatmaps of proteins of interest were generated using ggplot2. All figures were exported using ggplot2::ggsave, and supplementary protein lists and GO enrichment tables were exported using openxlsx package.

#### Animal experimental procedures

All experimental animal procedures were approved by the NIAAA Institutional Animal Care and Use Committee (protocol number: LMBB-BS-1). All rodents were maintained under tightly controlled lighting (12-h light/dark cycle), temperature (22±3 °C), and humidity (45-55%), with free access to rodent chow and water.

Young (2-4 months old) female and male, age-matched inbred global *Cyp2e1*-KO on 129X1/SvJ background and WT mice (n≥7-14/group) were gavaged with alcohol (ethanol) 5 g/kg/dose at 12-hour intervals for 1, 3, 5, and 7 consecutive doses (1-4 days). Control mice were gavaged with dextrose to match the energy balance of alcohol administration. The brain and blood were collected 1 h after alcohol exposure and stored at -80 °C until further characterization.

To further elucidate the important role of CYP2E1 in ARBD compared to NOX2 (another alcohol-induced oxidative stress generator), young female and male, age-matched global *Nox*2-KO mice (strain No. 002365, Jackson Laboratory, Bar Harbor, MA) were gavaged with alcohol 5 g/kg/dose at 12-hour intervals for 3 and 7 consecutive doses or dextrose as the control. The brain and blood were collected 1 h after alcohol exposure and stored at -80°C until further analysis.

#### Generation of CaMKIIα-Cre-mediated *Cyp2e1* knockout (*Cyp2e1-BKO*) mice and experimental procedure

*Cyp2e1-BKO* mice were generated by crossing *Cyp2e1*-floxed mice (*Cyp2e1*^fl/fl^), kindly provided by Dr. Vasilis Vasiliou (Yale University, Providence, CT), with CaMKIIα-Cre transgenic mice (Jackson Laboratory, No. 005359), which drives Cre recombinase in projection neurons across multiple brain regions including hippocampus, cortex, and striatum. Both transgenic lines were maintained on a C57BL/6 background. *Cyp2e1*^fl/fl^ mice without the Cre transgene served as wild-type (WT^fl^) littermate controls. Genotyping was performed by PCR analysis of ear genomic DNA. *Cyp2e1*-BKO mice were identified by the presence of both the floxed *Cyp2e1* allele and the CaMKIIα-Cre transgene. Successful deletion of CYP2E1 was confirmed by immunoblot and immunofluorescence analyses of hippocampal tissues.

Young female and male age-matched *Cyp2e1*-BKO mice and WT^fl^ littermate controls (n≥4–8/group) were treated with alcohol (ethanol) gavages following the same protocol described for global *Cyp2e1*-KO mice above. Briefly, mice were administered alcohol (5 g/kg/dose) at 12-hour intervals for 3 and 7 consecutive doses. Control mice received dextrose gavage to match the caloric content of alcohol administration. Brain tissues and blood were collected 1 h after alcohol exposure and stored at −80 °C until further analysis.

#### Immunofluorescence of FJC: Mouse Hippocampi

Frozen mouse brains were sectioned at 10 µm using a cryostat (Leica Biosystems). FJC staining was performed according to the manufacturer’s instructions (Histo-Chem Inc.). Briefly, brain sections were incubated in potassium permanganate solution, followed by FJC solution. Sections were then cleared in xylene and coverslipped with Fluoromount-G (Invitrogen). Fluorescence images were acquired using a confocal microscope (Carl Zeiss LSM 900, Oberkochen, Germany). Quantification of FJC-positive fluorescence was performed using ImageJ software (NIH). A consistent color threshold was applied to identify FJC-positive pixels, and the total fluorescence area and mean intensity above threshold were measured. The values were normalized to the control group mean and expressed as relative fluorescence intensity.

#### Immunofluorescence of 3-NT, CYP2E1, ZO-1: Mouse Hippocampi

Frozen mouse brains were sectioned at 10 µm using a cryostat (Leica Biosystems). Sections were incubated overnight at 4 °C with a primary antibody against 3-nitrotyrosine (3-NT) (Abcam). Alexa Fluor 488-labeled goat anti-rabbit IgG (Thermo-Fisher) was used as the secondary antibody. Sections were coverslipped with Fluoromount-G (Invitrogen). Fluorescence images were acquired using a confocal microscope (Carl Zeiss LSM 900, Oberkochen, Germany). Fluorescence quantification was performed using ImageJ (NIH). A consistent color threshold was applied to identify the pixels, and the total fluorescence area and mean intensity above threshold were measured. The values were normalized to the control group mean and expressed as relative fluorescence intensity.

#### BBB microvascular endothelial cell isolation: Mouse Hippocampi

Brain microvascular endothelial cells were isolated from mouse hippocampal samples, as described above. Briefly, mouse hippocampi were homogenized using a GentleMAC Dissociator (Miltenyi Biotec). The homogenate was centrifuged at 3,200 *g* for 30 minutes at 4 °C and aliquoted for MS-based proteomic analysis, as described below.

#### Mass spectrometry-based proteomic analysis: Mouse Hippocampi

Quantitative mass spectrometric analyses of hippocampal BBB microvascular endothelial proteins from controls and alcohol-exposed mice, along with bioinformatic studies, were conducted by Creative Proteomics (Shirley, NY, USA), as described above for the analysis of TJ/AJ proteins.

#### Immunoblot analysis: Mouse Hippocampal extracts

Mouse hippocampal specimens were homogenized in 1x RIPA buffer to prepare brain extracts. Due to the limited amount of individual mouse hippocampal tissue, protein lysates from 3-4 mice within the same experimental group were pooled per lane for immunoblot analysis. Equal amounts of proteins were separated by 10–15% SDS-PAGE and transferred to nitrocellulose membranes. Membranes were probed with the specific primary antibody against CYP2E1 (Abcam), 3-nitrotyrosine (Abcam), ubiquitination (Cell Signaling), Acrolein adducts (Abcam), NeuroD1 (Abcam), ZO-1 (Abcam), E-cadherin (Cell Signaling), Claudin-1 (Invitrogen), Claudin-5 (Invitrogen), or GAPDH (Cell Signaling). HRP-conjugated goat anti-rabbit or anti-mouse IgG (Cell Signaling) was used as the secondary antibody. Protein bands were visualized using an iBright FL1500 imager. The immunoreactive band intensities were quantified by densitometry using ImageJ software (National Institutes of Health), as previously described^2–4^.

#### Immunoprecipitation of BBB TJ/AJ proteins: Mouse Hippocampi

Immunoprecipitation was performed as previously described^3^, using hippocampal BBB endothelial extracts containing TJ/AJ proteins. Equal amounts of protein were incubated with the respective primary antibody against ZO-1 (Abcam) or Claudin-5 (Invitrogen) overnight at 4 °C. Pierce Protein A/G magnetic beads (Thermo-Fisher) were used according to the manufacturer’s instructions. Eluted proteins were separated by 10–15% SDS-PAGE and transferred to nitrocellulose membranes. Membranes were then probed with the primary antibody against 3-NT (Abcam) or anti-ubiquitin antibody (Cell Signaling), followed by incubation with the HRP-conjugated secondary antibody, as described above.

#### Blood alcohol concentration (BAC) measurement

BAC was measured using a colorimetric Ethanol Assay Kit (Abcam) by following the manufacturer’s instructions. Briefly, the whole blood was collected from the trunk blood after decapitation to obtain serum by centrifugation at 8,000 rpm for 5 min. BAC was determined by measuring the oxidation of ethanol in the presence of alcohol oxidase, which generates a colorimetric product detected by absorbance measurement at 570 nm. BAC values were expressed as mg/dL and compared across treatment groups to confirm equivalent alcohol exposure.

#### Novel object recognition (NOR) test

Cognitive performance was assessed 48 hours after the last dose of ethanol or dextrose administration using the NOR test to evaluate the tendency of mice to explore a novel object, which has been reported to be mainly dependent on hippocampal function^7^. The test consisted of three sequential phases. In the habituation phase, each mouse was placed in the empty arena and allowed to freely explore for 5 minutes. In the familiarization phase, two identical objects were placed in the arena, and the mouse was allowed to explore for 10 minutes. In the novel object phase, one familiar object was replaced with a novel object, and the mouse was allowed to explore for 10 minutes. The NOR test was performed on the same day, with familiarization and novel object phase conducted in the morning and afternoon, respectively. Object exploration times were recorded and analyzed using AnyMaze software (Stoelting Co.). Cognitive performance was expressed as a preference index, calculated as the time spent exploring the novel object divided by the total exploration time of both objects, multiplied by 100 to express as a percentage.

#### Rotarod test

Motor coordination^7^ was assessed using the rotarod apparatus (Med Associates Inc., ENV-574M). A computer-interfaced rotarod accelerating from 4 to 40 rotations per min was used, with a 30-minute interval between trials. Prior to alcohol or dextrose exposure, mice underwent a training session consisting of three trials. Following the final alcohol or dextrose gavage, motor performance was assessed in three test trials (24 hours after the last gavage). The cutoff duration set per test was 350 seconds. The latency to fall from the rotating rod was recorded for each trial per mouse. All trials were conducted during the light phase, and the apparatus was cleaned between trials.

#### Neuro-2a cell treatment and cell viability assay

Murine Neuro-2a (N2a) neuroblastoma cells (ATCC) were maintained in Dulbecco’s Modified Eagle Medium (DMEM) in a humidified 37 °C incubator with 5% CO₂. Cells were pretreated with a CYP2E1 inhibitor chlormethiazole (CMZ) at 20 or 40 µM, or N-acetylcysteine (NAC) at 1 or 2 mM, for 12 hours prior to alcohol exposure at 12.5, 25, or 50 mM for additional 12 hours. Cell viability was assessed using the MTT assay kit (Abcam), as previously described^2–4^. Briefly, cells were incubated with MTT reagent at 37 °C for 3 hours. MTT solvent was then added, and cell viability was determined by measuring absorbance at OD 590 nm using a microplate reader.

#### hCMEC treatment and immunoblot analysis

Human cerebral microvascular endothelial cells (hCMEC/D3; Millipore Sigma) were maintained in EndoGRO-MV complete medium in a humidified 37 °C incubator with 5% CO₂. Cells were pretreated with chlormethiazole (CMZ) at 20 µM for 12 hours and exposed to 12.5 mM ethanol for additional 12 hours, and cells were harvested. Equal amounts of proteins were separated by 10–15% SDS-PAGE and transferred to nitrocellulose membranes^2–4^. Membranes were probed with the primary antibody against CYP2E1 (Abcam), 3-nitrotyrosine (3-NT, Abcam), ZO-1 (Abcam), Claudin-5 (Invitrogen), and GAPDH (Cell Signaling), followed by the HRP-conjugated secondary antibody and ECL detection as described above.

#### Statistical analysis

Statistical analyses were performed using GraphPad Prism version 10 (GraphPad Software, San Diego, CA, USA). One-way ANOVA was used for comparisons among three or more groups, and two-way ANOVA was used for comparisons involving two independent variables. Tukey’s multiple comparison post-hoc test was applied in all cases. Data are presented as mean ± SD, and differences were considered statistically significant at p-value < 0.05.

---

**Extended Figure 1:**
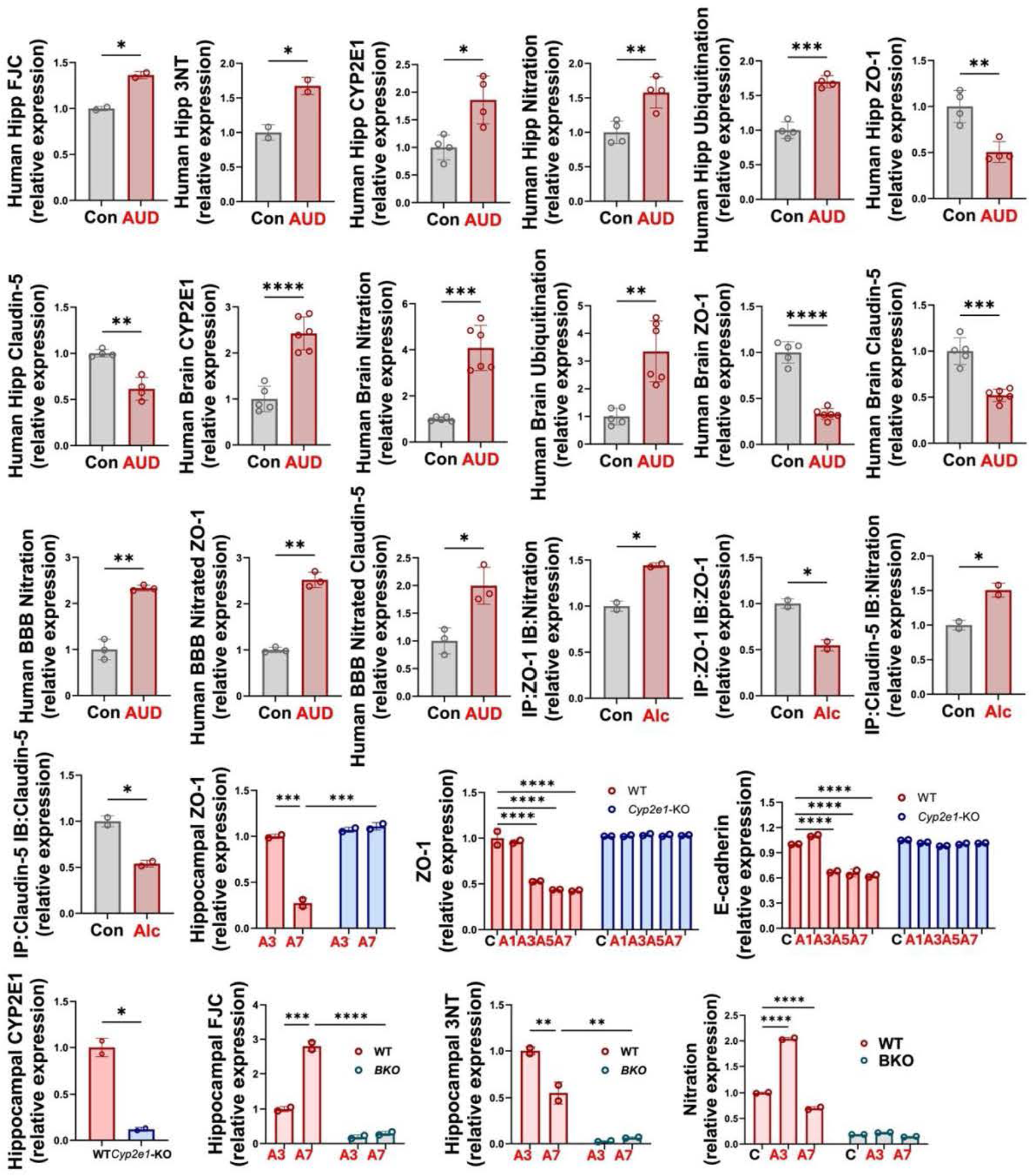
Quantification graphs for human, mouse, and cell data. Quantification of immunofluorescence and immunoblot data from all human and experimental groups. Human brain hippocampal data: FJC, 3-NT, CYP2E1, nitration, ubiquitination, ZO-1, and Claudin-5 in control vs. AUD individuals. Human BBB nitrated protein data: total nitration, nitrated ZO-1, and nitrated Claudin-5 in control vs. AUD BBB fractions. Mouse hippocampal BBB co-immunoprecipitation data: IP:ZO-1/IB:Nitration, IP:ZO-1/IB:ZO-1, IP:Claudin-5/IB:Nitration, and IP:Claudin-5/IB:Claudin-5 from control and alcohol-exposed mice. Mouse WT vs. *Cyp2e1*-KO data: hippocampal CYP2E1, ZO-1, E-cadherin, ZO-1, FJC, and 3-NT. Mouse WT vs. *Cyp2e1*-BKO data: hippocampal FJC, 3-NT, nitration. All data represent mean ± SD; *p < 0.05, **p < 0.01, ***p < 0.001, and ****p < 0.0001.

**Extended Figure 2:**
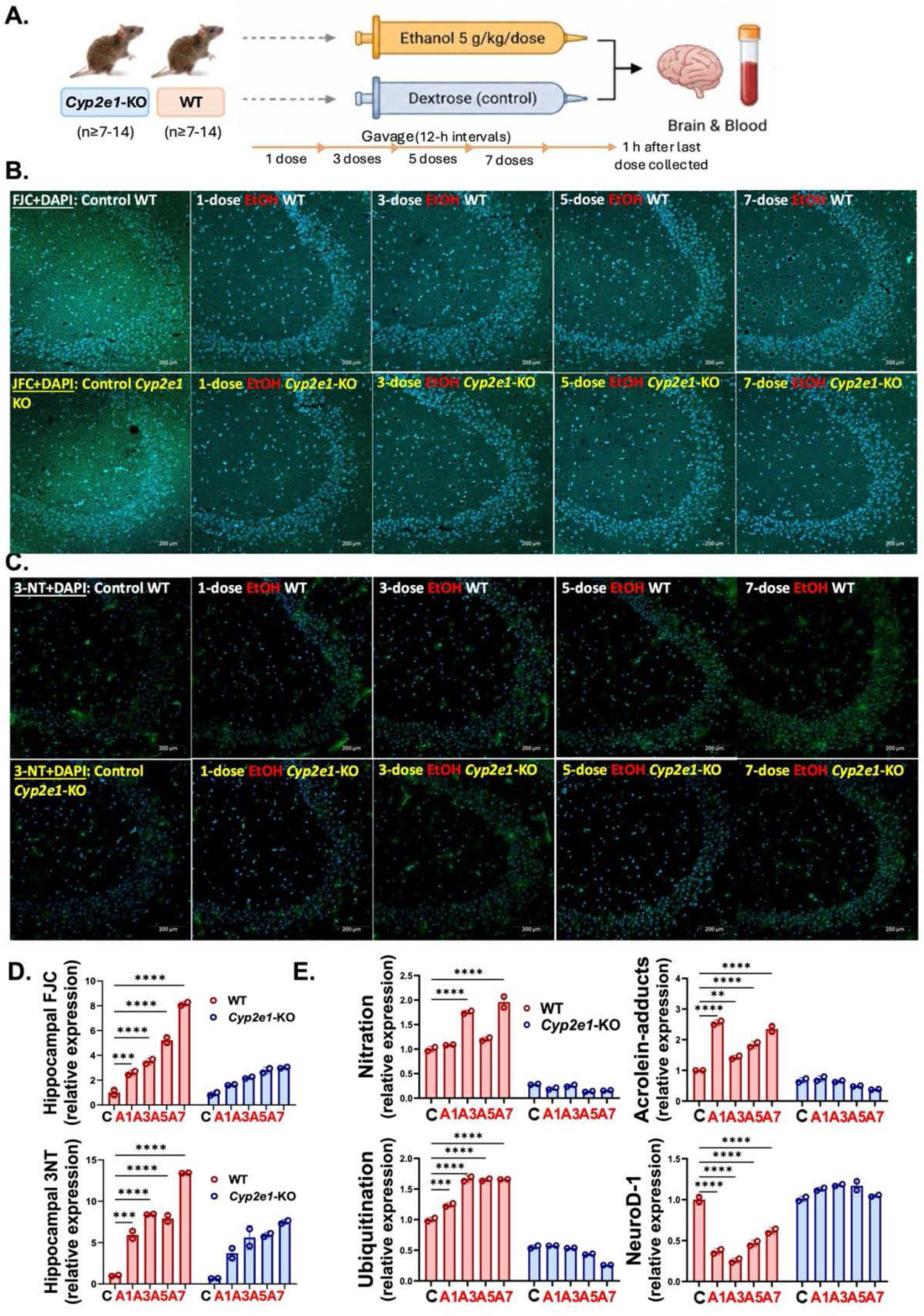
Schematic of experimental alcohol exposure, DAPI co-staining image, and quantification of hippocampal neurodegeneration and oxidative PTMs. (**A**) Schematic of experimental alcohol exposure for WT and *Cyp2e1*-KO mice. (**B**) Representative FJC with DAPI co-staining from hippocampal sections of WT and *Cyp2e1*-KO mice. (**C**) Representative 3-NT with DAPI co-staining from hippocampal sections of WT and *Cyp2e1*-KO mice. (**D - E**) Quantification of hippocampal FJC signal, hippocampal 3-NT signal, nitrated proteins, ubiquitinated proteins, acrolein adducts, and NeuroD1 from immunoblot analyses in WT and *Cyp2e1*-KO mice. Data represent mean ± SD; **p < 0.01, ***p < 0.001, and ****p < 0.0001.

**Extended Figure 3:**
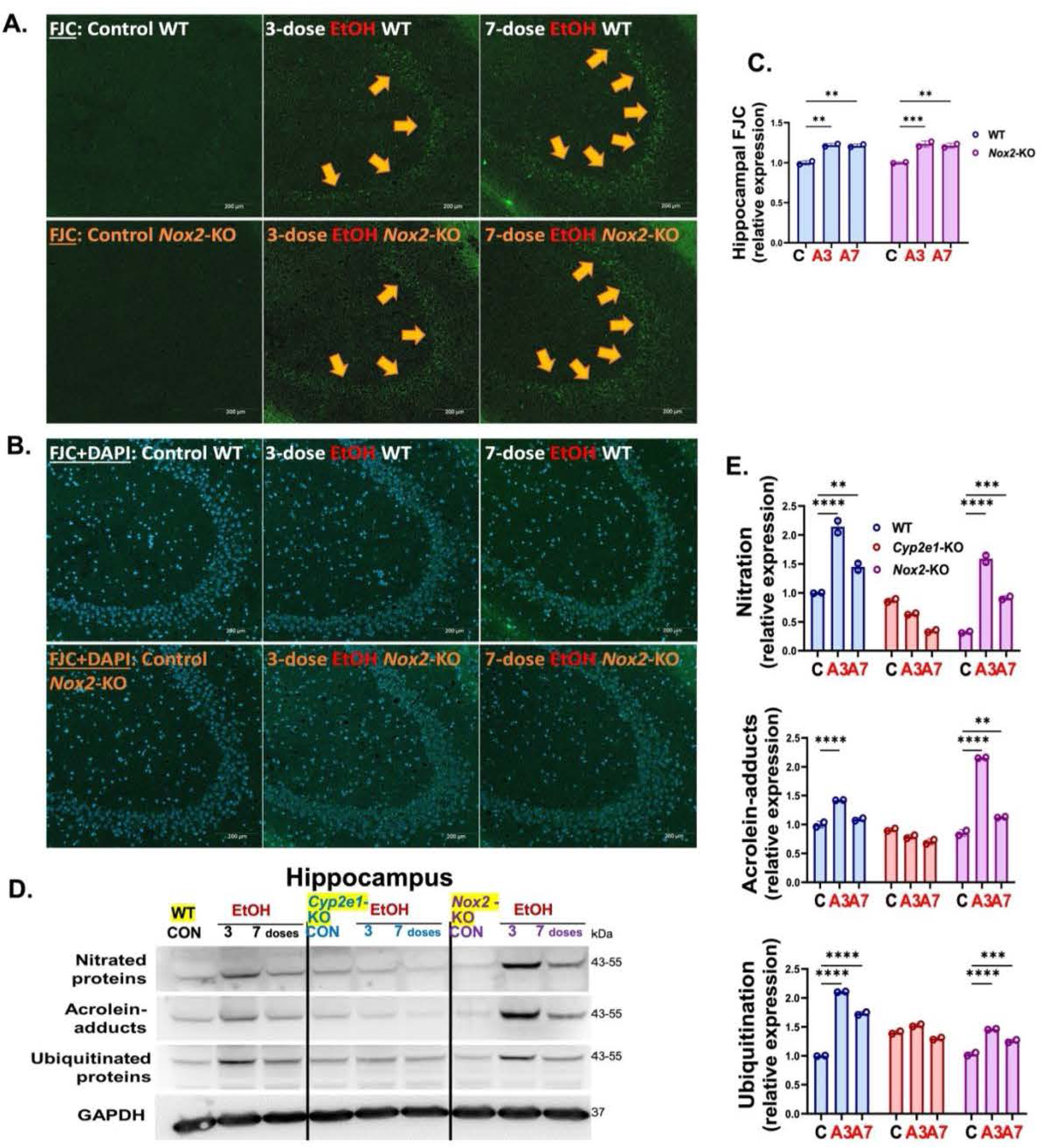
NOX2 deletion does not protect against alcohol-induced hippocampal neurodegeneration and oxidative PTMs. (**A - B**) Representative FJC immunofluorescence images with DAPI co-staining from hippocampal sections, showing comparable neurodegeneration (orange arrows) between WT and *Nox2*-KO mice. (**C**) Quantification of hippocampal FJC signal in WT and *Nox2*-KO mice, showing no significant difference between genotypes. (**D**) Representative immunoblots of hippocampal lysates from WT, *Cyp2e1*-KO, and *Nox2-*KO mice, showing alcohol-upregulated protein nitration, acrolein adducts, and ubiquitination in both WT and *Nox2*-KO mice, but markedly reduced or absent in *Cyp2e1*-KO mice. GAPDH served as the loading control. **E**) Quantification of nitration, acrolein adducts, and ubiquitination from immunoblot analyses in WT, *Cyp2e1*-KO, and *Nox2*-KO mice. Data represent mean ± SD; **p < 0.01, ***p < 0.001, and ****p < 0.0001.

**Extended Figure 4:**
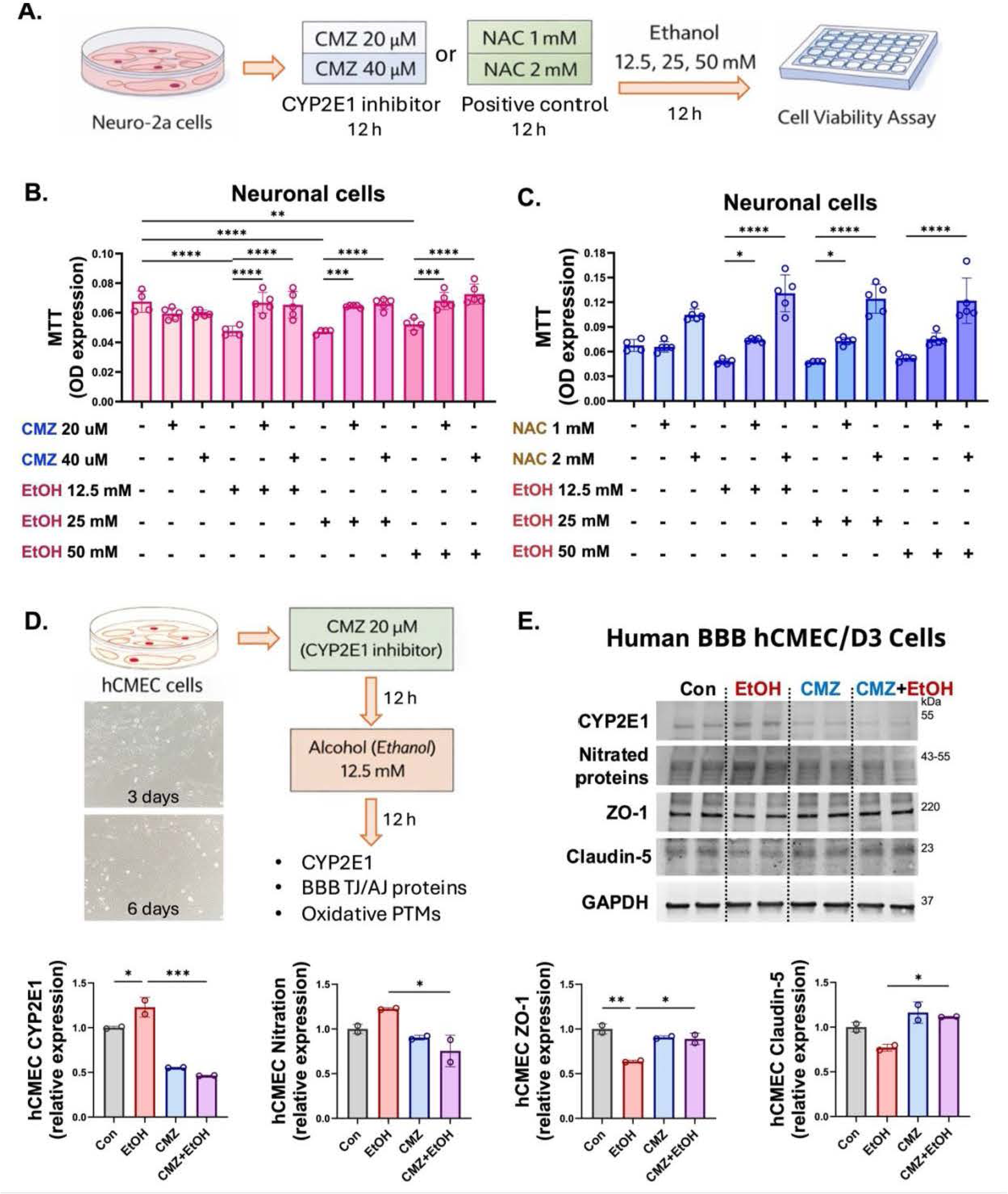
CYP2E1 inhibition prevents neuronal and BBB microvascular endothelial cells from alcohol-induced cell damage. (**A**) Schematic of *in vitro* neural N2a cell experimental design. (**B - C**) MTT cell viability assay results in N2a cells treated with CMZ or NAC and alcohol (EtOH), showing that CMZ or NAC pretreatment attenuates alcohol-induced cell death, respectively. Data represent mean ± SD; **p < 0.01, ***p < 0.001, ****p < 0.0001. (**D**) Schematic of human BBB hCMEC/D3 cell experimental design. (**E**) Representative immunoblots of hCMEC/D3 cells treated with control, alcohol (EtOH), CMZ, or CMZ + EtOH, showing that alcohol-induced elevation of CYP2E1 and nitrated proteins, and reduction of ZO-1 and Claudin-5, were prevented by CMZ pretreatment. GAPDH served as the loading control. Data represent mean ± SD; *p < 0.05, **p < 0.01, and ***p < 0.001.

**Supplementary Table 1.** Australian cohort of post-mortem donor brains.

| **ID** | **Classification** | **Age years** | **Sex** | **Ethnicity** | **Cause of death** | **(DSM5) DSMV Alcohol classification** | **Liver_class** | **BAC (Blood alcohol concentration)** | **Alcohol Lifetime use** | **Abstinence_yrs** | **AUDIT_C Score** | **Phosphatidylethanol (PEth) measurement** |
|---|---|---|---|---|---|---|---|---|---|---|---|---|
| 633 | Control | 40 | Male | European | Respiratory |  | Normal | Not detected | N/K | 0 |  |  |
| 477 | Control | 52 | Female | European | Cardiac |  | Normal |  | 99 | 0 | 3 | 0.96 |
| 498 | Control | 24 | Male | European | Cardiac |  | Steatosis |  | 22 | 0 | 4 | 0 |
| 551 | Control | 51 | Female | European | Cardiac |  | Steatosis |  | 10 | 15 | 0 | 0.08 |
| 693 | Control | 51 | Male | European | Cardiac |  | Congestion | Not detected | 168 | 0 | 4 | 0.13 |
| 713 | Control | 47 | Male | European | Cardiac |  | Steatosis | not detected | 207 | 0 | 3 |  |
| 723 | Control | 56 | Female | European | Cardiac |  | Normal | not detected | 385 | 0 | 4 | 0.25 |
| 738 | Control | 58 | Male | European | Cardiac |  | Steatosis | not performed | 30 |  | 2 |  |
| 757 | Control | 46 | Male | European | Respiratory |  | Steatosis | 0.007g/100mL | 186 | 0 | 4 | 0.35 |
| 769 | Control | 49 | Male | European | Cardiac |  | Congestion | not detected |  |  |  |  |
| 787 | Control | 29 | Female | European | Cardiac |  | Congestion | not detected |  | 0 | 1 |  |
| 795 | Control | 60 | Female | European | Cardiac |  | Steatosis | not detected |  | 0 |  | 0 |
| 804 | Control | 45 | Female | European | Cardiac |  | Normal | not detected | 15 | 0 | 2 | 0 |
| 811 | Control | 54 | Male | European | Cardiac |  | Steatosis | not detected |  |  |  | 0 |
| 814 | Control | 40 | Male | European | Unknown |  | Steatosis | not detected | 1 | 0 | 1 |  |
| 830 | Control | 45 | Female | European | Toxicity |  | Normal | not detected |  |  |  |  |
| 736 | AUD | 69 | Male | European | Cardiac | Remission | Steatosis |  | 1042 | 19 |  |  |
| 870 | AUD | 84 | Male | European | COPD | Remission | Cirrhosis |  | 3785 | 5 |  |  |
| 245 | AUD | 54 | Male | European | Blood Loss | Mild | Steatosis | 0.283g/100mL | 3394 | 0 | 12 | 70.55 |
| 474 | AUD | 41 | Male | European | Cardiac | Mild | Steatosis |  | 408 | 0 | 11 | 0.11 |
| 530 | AUD | 56 | Female | European | Toxicity | Mild | Normal | 0.074 g/100ml | 905 | 0 | 11 | 21.17 |
| 584 | AUD | 52 | Female | European | Respiratory | Moderate | Normal | not detected | 1272 | 0 | 10 | 8.19 |
| 620 | AUD | 61 | Female | European | Cardiac | Severe | Congestion | 0.039 g/100 mL | 918.3 | 0 | 9 | 10.52 |
| 622 | AUD | 58 | Male | European | Cardiac | Moderate | Steatosis | Not detected | 2032 | 1 | 11 | 3.42 |
| 641 | AUD | 43 | Male | European | Unknown | Severe | Normal | 0.103g/100 mL | 1839 | 0 | 12 | 32.04 |
| 654 | AUD | 49 | Male | European | Cardiac | Severe | Normal | 0.03g/100L | 1181 | 0 | 11 | 10.16 |
| 695 | AUD | 43 | Female | European | Unknown | Mild | Steatosis | not detected | 128 | 0 | 9 | 2.36 |
| 715 | AUD | 32 | Female | European | Toxicity | Severe | Cirrhosis | 0.0424 g/100mL | 36135 | 2 | 12 | 18.05 |
| 719 | AUD | 44 | Male | European | Cardiac | Severe | Steatosis | 0.309 g/100 ml | 2922 | 0 | 12 | 74.5 |
| 779 | AUD | 51 | Male | European | Hepatic | Severe | Steatosis | 0.02 g/100 ml | 1971 | 0 | 12 | 25.13 |
| 813 | AUD | 50 | Female | European | Toxicity | Mild | Normal | 0.243 g/100ml | 1055 | 0 | 6 | 62.02 |
| 853 | AUD | 53 | Male | European | Cardiovascular | Severe | Steatosis | not detected | 1553 | 0 | 11 | 0.46 |
| 861 | AUD | 47 | Female | European |  | Moderate |  |  | 962 | 0 | 12 | 16.85 |

**Supplementary Table 2.** Korean cohort of post-mortem brains.

| **Control** | **ID** | **Gender** | **Age** | **Height (cm)** | **Weight (kg)** | **BAC (Body fluid)** | **Past Medical History** | **Tissue Pathology** | **Cause of death** |
|---|---|---|---|---|---|---|---|---|---|
| 1 | 2025-H-25671 | male | 56 | 171 | 54 | 0 | hypertension | coronary artery atherosclerosis | acute myocardial infarction |
| 2 | 2021112912 | male | 54 | 166 | 81 | 0 | hypertension, diabetes mellitus | coronary artery atherosclerosis | acute myocardial infarction |
| 3 | 2021110110 | male | 18 | 177 | 70 | 0 | Long QT syndrome | none | acute cardiac death |
| 4 | 2021101815 | male | 40 | 171 | 75 | 0 | none | none | acute cardiac death |
| 5 | 2021101814 | male | 60 | 161 | 69 | 0 | hypertension | aortic valve regurgitation, pulmonary edema | congestive heart failure |
| **Alcohol-intoxicated** | **ID** | **Gender** | **Age** | **Height (cm)** | **Weight (kg)** | **BAC (Body fluid)** | **Past Medical History** | **Tissue Pathology** | **Cause of death** |
| 1 | 2021110813 | female | 20 | 170 | 61 | 0.061 | alcohol use disorder | alcoholic liver disease | acute cardiac death |
| 2 | 2023102307 | female | 60 | 156 | 60 | 0.074 | alcohol use disorder | alcoholic liver disease | hanging (suicide) |
| 3 | 2021032914 | female | 65 | 153 | 42 | 0.265 | alcohol use disorder | alcoholic liver disease | postural asphyxia in acute alcohol intoxication |
| 4 | 2021041606 | male | 34 | 180 | 85 | 0.038 | alcohol use disorder | alcoholic liver disease | acute cardiac death |
| 5 | 2025-H-24128 | male | 28 | 178 | 69 | unknown | alcohol use disorder | alcoholic liver disease | acute cardiac death |
| 6 | 2025121502 | male | 53 | 155 | 65 | unknown | alcohol use disorder | Liver cirrhosis | Liver failure |

